# KSSDstrain links genome typing to lineage tracking through phylogenetic placement

**DOI:** 10.64898/2026.12.14.774067

**Authors:** Hang Yang, Huiguang Yi

## Abstract

KSSDstrain uses sequence sketches to place genomes on a reference tree. Each placement defines a type that can be grouped with others without reprocessing genomes. We built references for 330 bacterial species. Across five species, mean normalized mutual information with established classifications ranged from 0.787 to 0.847. In three retrospective SARS-CoV-2 comparisons, dominant types and Pango labels dated two replacements to the same week and differed by one week for the third. Different types dominated Omicron BA.1 in England and South Africa, yet the same seven types accounted for approximately 91% of BA.1 genomes in each country.

## Introduction

A genome can enter a surveillance database before the lineage it belongs to has a name. As the lineage expands, investigators may divide it into sublineages or combine several groups to describe a broader change in the population [1, 2]. How can a typing system let investigators count earlier samples under a new definition without reprocessing their genomes?

Multilocus sequence typing (MLST) gave laboratories a common way to describe isolates through their allelic profiles [3]. Core genome MLST (cgMLST) extends the comparison across a larger set of loci, and HierCC groups profiles at several levels of relatedness [4, 5]. PopPUNK assigns genomes to clusters using distances estimated from sequence sketches. Iterative-PopPUNK resolves structure at multiple scales [6, 7]. These approaches illustrate the value of keeping a detailed record of each isolate alongside broader group assignments.

Phylogenetic placement supplies another such record. It locates a query on a reference tree [8, 9], preserving information about how its position relates to others. Researchers have used placement to type bacterial strains from partial genotypes [10], compare the distribution of metagenomic sequences across branches [11] and assign SARS-CoV-2 genomes to named lineages [12, 13]. These applications suggest a way to preserve the connection between an individual genome and a population count.

We developed KSSDstrain to use the placement itself as a genome type. Kssdtree uses compact genome representations, or sketches, to retrieve close relatives of each query and infer a tree for the resulting collection [14, 15]. KSSDstrain uses the same sketching principle with a fixed tree for each species. This gives positions a common meaning across batches, so earlier and later queries can be counted together. We evaluated the resulting types against three bacterial classifications. We then asked how the choice of placements affects estimates of when one SARS-CoV-2 lineage overtakes another and how common each lineage is among sampled genomes.

## Results

### Each genome receives a type on a shared reference tree

For each supported species, KSSDstrain stores a reference tree and the sketches of the genomes used to build it. The software compares a query sketch with those reference sketches and uses the resulting distances to place the query on the tree. It records the inferred position as a placement identifier (Placement ID). Queries processed at different times can therefore be compared by ID when they share the same reference tree and numbering scheme (Fig. 1).

**Fig. 1.**
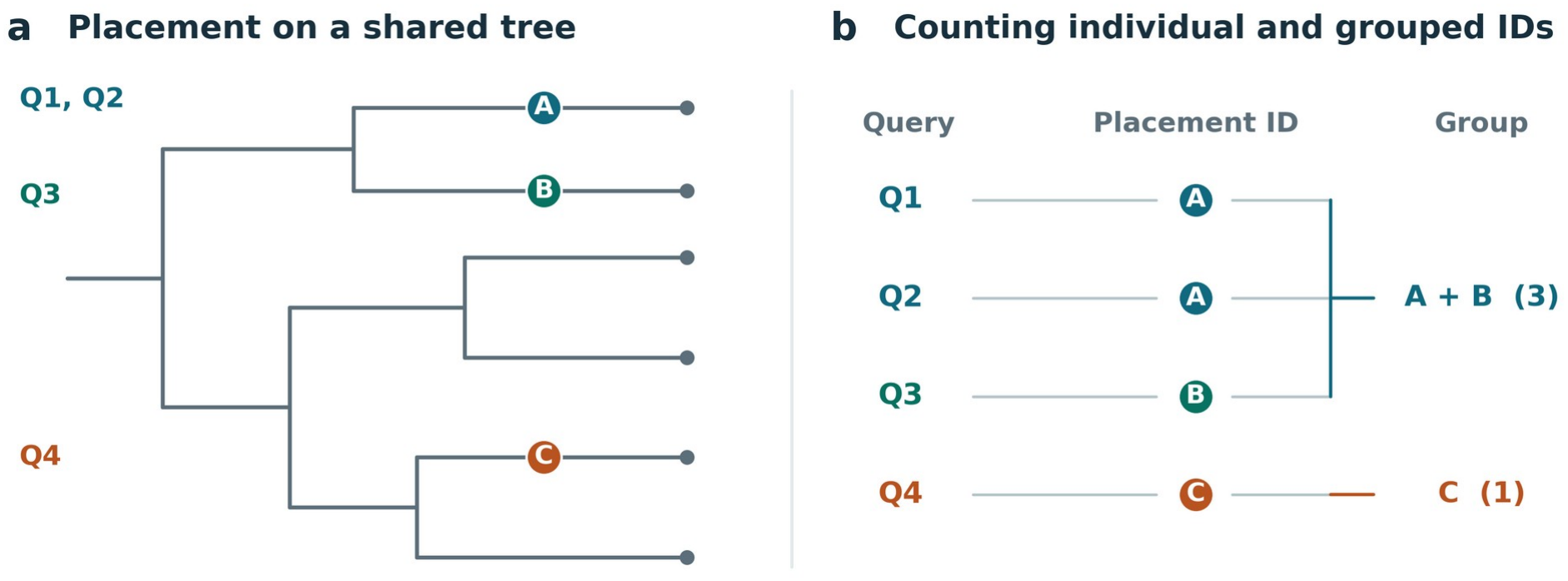
Counting genomes by placement and by lineage. **a** Four queries map to three positions on a fixed reference tree. Gray tips represent reference genomes. **b** A lineage defined by positions A and B includes three queries. The individual counts remain available if the lineage is later subdivided. Letters denote illustrative IDs.

Of 1,932,812 assemblies in AllTheBacteria release 0.2, 1,858,610 passed quality control [16, 17]. We grouped assemblies by species using the Genome Taxonomy Database (GTDB) taxonomy [18]. After filtering and limiting each tree to 2,000 genomes, we obtained reference trees for 330 bacterial species. Together, the trees, sketches and genome lists occupied approximately 369 MB.

The client computes a sketch locally and sends it to the server. For assemblies of unknown species, the server uses the closest GTDB match to select a tree. For sequencing reads, MetaKSSD [19] estimates species composition using a separate marker database. KSSDstrain proceeds with placement when the dominant species has a reference tree and accounts for at least 90% of the estimated abundance.

### Agreement with established bacterial types varies by species

For each of five bacterial species, we compared Placement IDs with multilocus sequence types and 100-locus cgMLST profiles generated with chewBBACA [4] in a sample of 5,000 assemblies. We evaluated agreement with single-nucleotide polymorphism (SNP) clusters in a separately selected sample of 5,000 assemblies per species from the National Center for Biotechnology Information (NCBI) Pathogen Detection database [20]. Reference genomes were excluded from both comparisons. We used normalized mutual information (NMI) to measure how much knowing one classification tells us about another [21].

Averaged across species, NMI was 0.836 for MLST, 0.847 for the 100-locus profiles and 0.787 for SNP clusters (Fig. 2). Agreement varied least for the 100-locus profiles (0.808–0.866) and most for SNP clusters (0.603–0.888). The ranking of the three comparisons depended on the species.

**Fig. 2.**
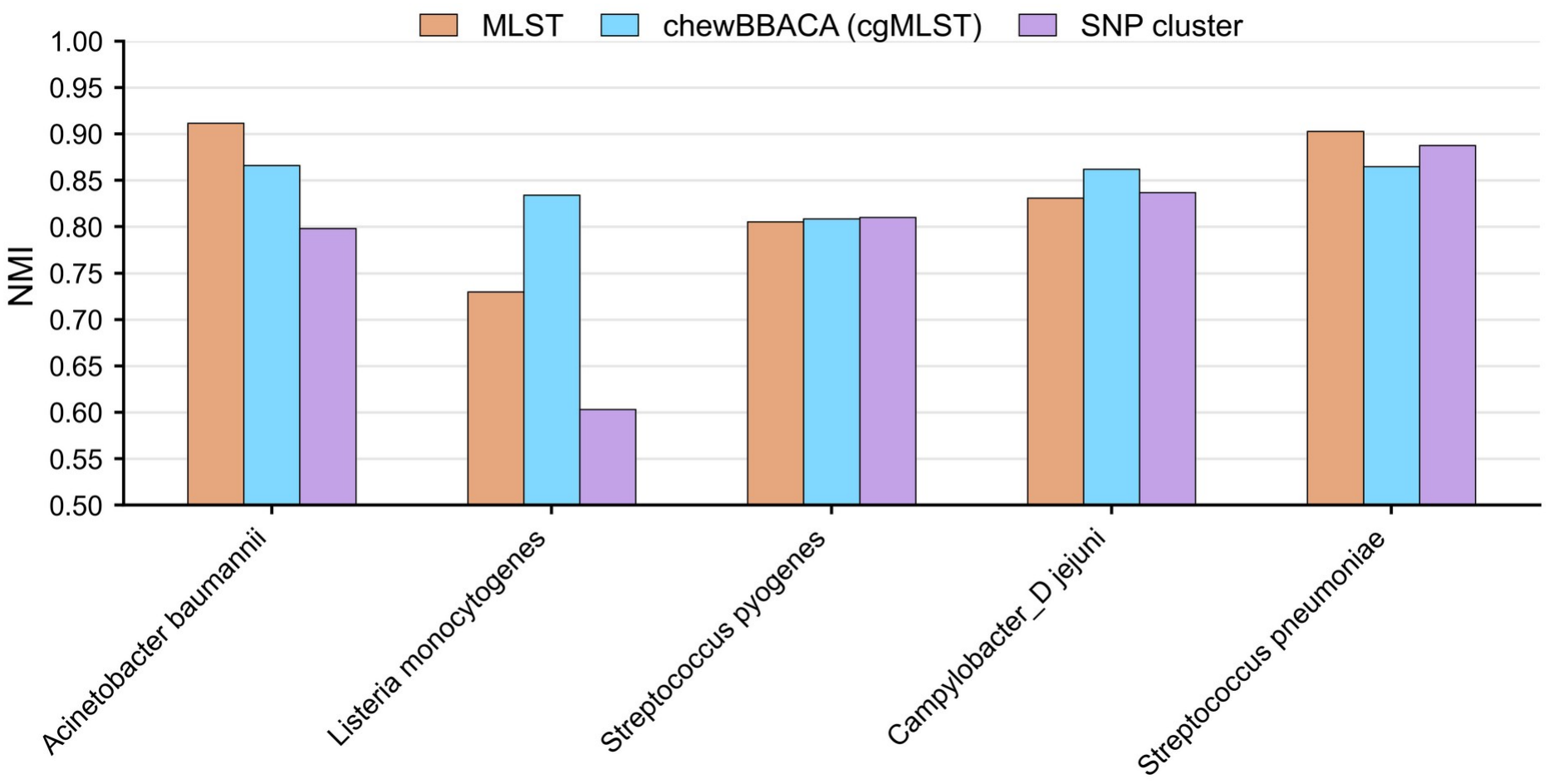
Agreement between Placement IDs and three bacterial typing schemes. The MLST analysis included 21,275 assemblies with an assigned type, including 1,409 of the 5,000 *A. baumannii* assemblies. Each of the other comparisons included 5,000 assemblies per species. The vertical axis starts at 0.50. *Campylobacter_D jejuni* follows GTDB nomenclature.

In *Acinetobacter baumannii*, the MLST comparison gave an NMI of 0.912 among assemblies with an assigned type. In *Listeria monocytogenes*, agreement with the 100-locus profiles exceeded agreement with SNP clusters by more than 0.20. In *Streptococcus pyogenes*, all three comparisons gave values close to 0.81. The largest NMI for SNP clusters occurred in *Streptococcus pneumoniae* (0.888).

### Query time was shortest for KSSDstrain at all four batch sizes

We measured query time and peak memory on matched batches of *A. baumannii* assemblies. Using a precomputed reference, KSSDstrain had the shortest mean runtime at each batch size (Fig. 3). At 1,000 assemblies, MLST took 16.8 times as long as KSSDstrain and chewBBACA took 3.6 times as long (Table 1). The largest difference for both comparisons occurred at 100 assemblies.

**Fig. 3.**
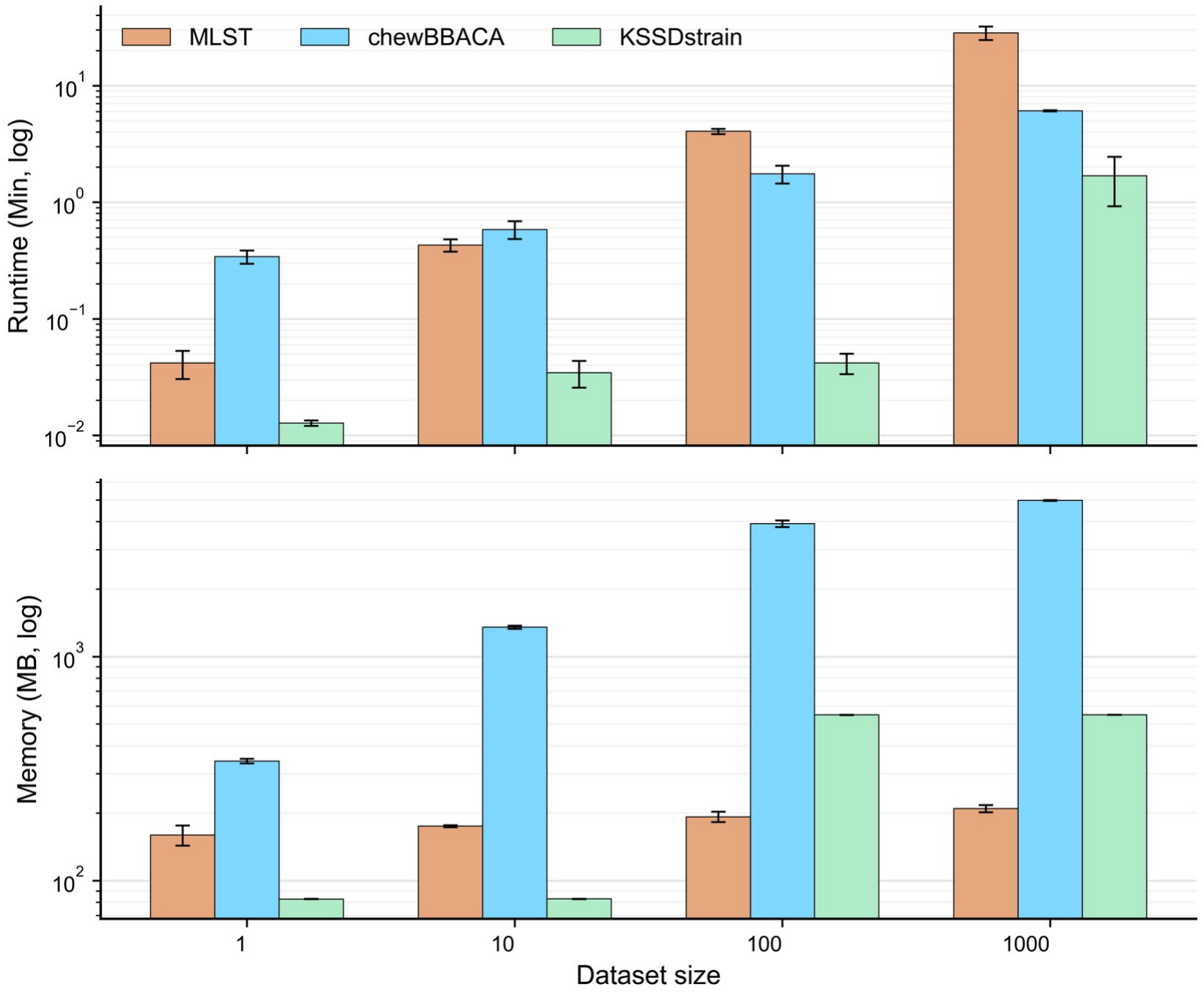
Runtime and peak memory for typing *A. baumannii* assemblies. The upper panel shows wall-clock time and the lower panel shows peak memory. Both vertical axes are logarithmic. Each batch size was tested in ten paired replicates, with the same genomes used for all three methods in each replicate.

**Table 1.** Mean runtime relative to KSSDstrain by number of assemblies.

| **Runtime ratio** | **1** | **10** | **100** | **1000** |
|---|---|---|---|---|
| MLST / KSSDstrain | 3.3 | 12.4 | 97.0 | 16.8 |
| chewBBACA / KSSDstrain | 26.7 | 16.9 | 41.9 | 3.6 |

KSSDstrain used less peak memory than chewBBACA at every batch size. Compared with MLST, KSSDstrain used less memory for 1 and 10 assemblies and more for 100 and 1,000.

### A single ID per lineage identified the crossover to within one week

We next examined 16,641,387 SARS-CoV-2 genomes with both a Placement ID and a Pango lineage label [1]. These genomes occupied 8,688 placements and spanned 3,814 Pango lineages. The two classifications had an NMI of 0.603. We asked how this correspondence at the genome level translated into agreement about the timing of lineage replacement in Japan, England and South Africa [22–24].

For each lineage, we selected the most frequent ID over the full observation period in that location. We then counted all genomes with that ID in each collection week. We defined the crossover as the first week in which the incoming lineage exceeded its predecessor and applied the same rule to the two dominant IDs (Table 2).

**Table 2.** Crossover weeks estimated from Pango groups and their dominant Placement IDs.

| **Location** | **Lineage change** | **Dominant IDs** | **Pango week** | **ID week** |
|---|---|---|---|---|
| Japan | R.1 → B.1.1.7 | 815 → 7303 | 22 Mar 2021 | 22 Mar 2021 |
| England | BA.1 → BA.2 | 6945 → 5224 | 21 Feb 2022 | 28 Feb 2022 |
| South Africa | BA.1 → BA.2 | 6959 → 5222 | 17 Jan 2022 | 17 Jan 2022 |

In Japan, ID 815 accounted for 91.7% of R.1 genomes and ID 7303 for 90.0% of B.1.1.7 genomes. Both classifications placed the national crossover in the week of 22 March 2021 (Additional file 1, Fig. S1). The crossover occurred earliest in Aichi and latest in Nagano. The two classifications agreed on the week at each of five locations (Fig. 4 and Additional file 1, Fig. S9).

**Fig. 4.**
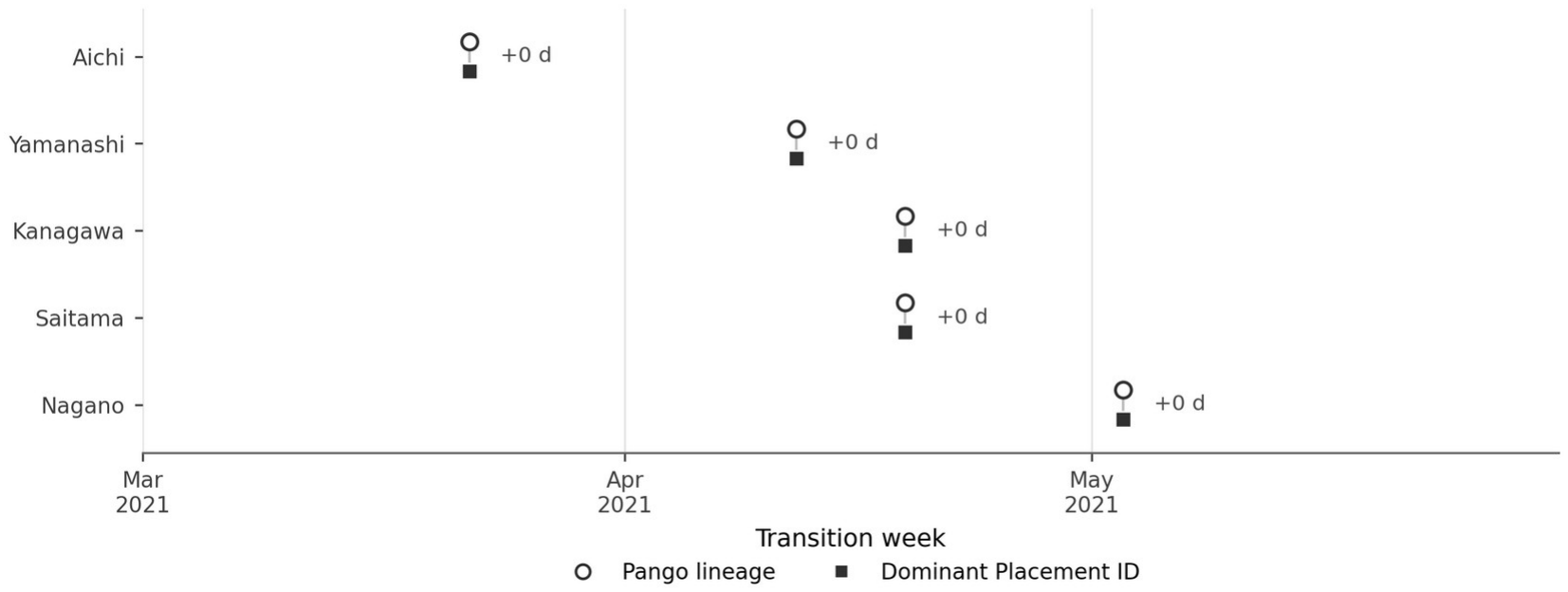
Timing of the replacement of R.1 by B.1.1.7 in Japan. Circles mark the first week in which B.1.1.7 exceeded R.1. Squares mark the first week in which ID 7303 exceeded ID 815. The paired symbols show the same collection week in each location.

A single placement represented a much smaller fraction of each Omicron lineage. In England, the dominant IDs represented 37.7% of BA.1 and 31.3% of BA.2 genomes. Their weekly counts crossed one week after the Pango counts. In South Africa, the dominant IDs represented just 22.6% and 30.2% of the corresponding lineages, yet the two crossovers fell in the same week (Additional file 1, Figs. S3 and S5).

### Grouped placements capture a larger fraction of each lineage

To estimate lineage frequencies, we ranked IDs separately for each lineage and location and grouped the eight most frequent IDs, resolving overlaps between groups within each location. Coverage measures the fraction of a lineage captured by the selected IDs. Precision measures the fraction of genomes carrying those IDs that belong to the lineage (Fig. 5).

**Fig. 5.**
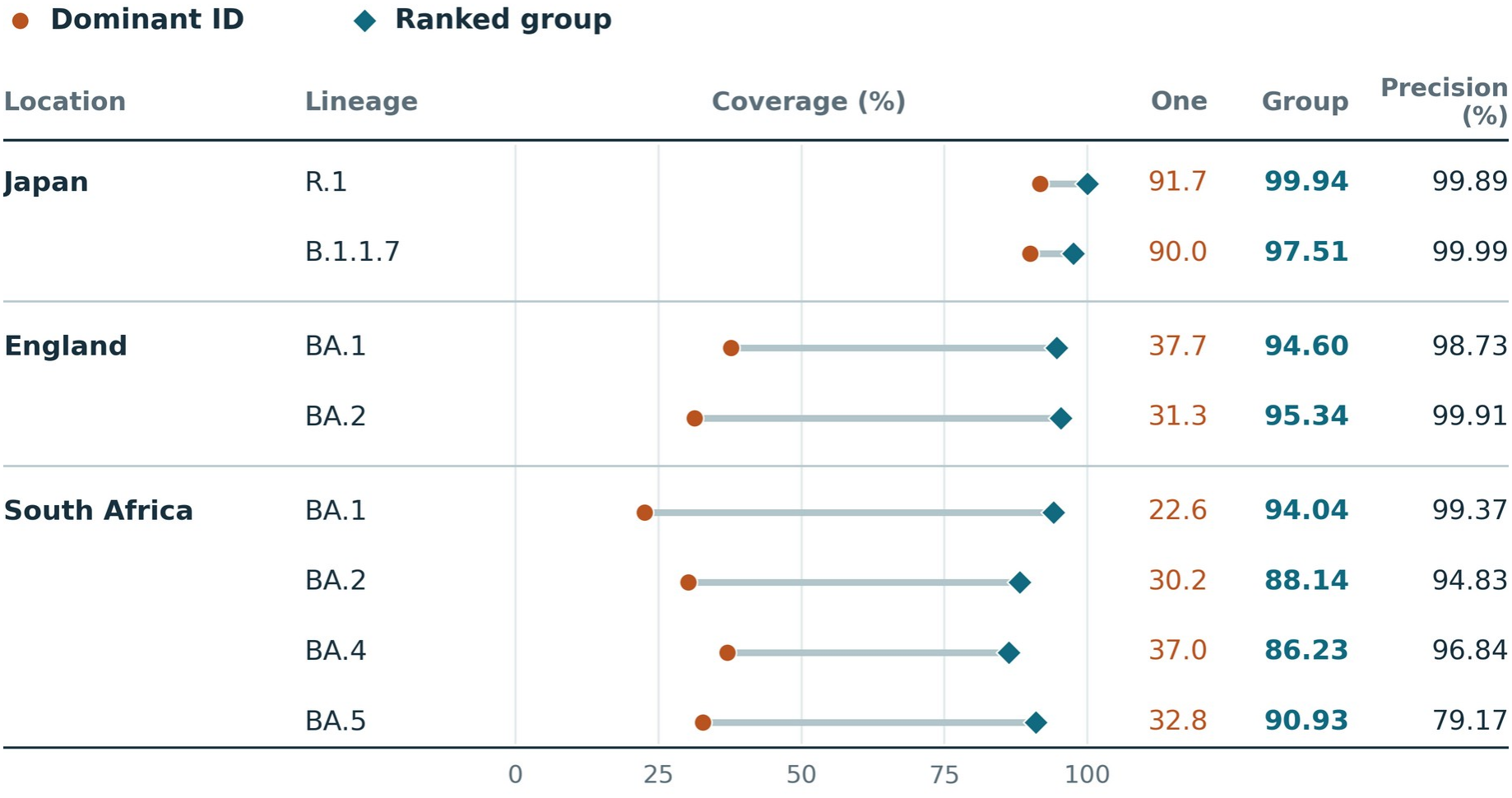
Lineage coverage and precision of locally selected placements. Circles give coverage for the dominant ID. Diamonds give coverage for the ranked group. The final column gives the precision of the group. The composition plots display eight ranks per lineage. After overlapping assignments were resolved, the weekly BA.4 series used seven IDs (Additional file 1, Tables S1–S3).

In England, eight IDs covered 94.60% of BA.1 and 95.34% of BA.2, with corresponding precision estimates of 98.73% and 99.91%. In Japan, coverage exceeded 97% for both lineages. The weekly profiles show how much of the rise and fall in lineage frequency was captured by these groups (Additional file 1, Figs. S2 and S4).

In South Africa, BA.4 became the most frequent of the four focal groups in the week of 11 April 2022. By the week of 27 June, BA.5 accounted for 50.4% of sampled genomes (Additional file 1, Fig. S6). The selected IDs captured 90.93% of BA.5 genomes over the study period. Of the genomes carrying those IDs, 79.17% belonged to BA.5.

The ratio of coverage to precision gives the size of the selected group relative to the Pango group. Across the full observation period, this ratio implies that the grouped counts in England were approximately 4.2% below the BA.1 total and 4.6% below the BA.2 total. In South Africa, the BA.5 count was approximately 14.9% above the Pango total. The group included more genomes from other lineages than it missed from BA.5.

### The leading placements were the same in both countries but differed in rank

A single ID may represent different fractions of a lineage in different populations. We therefore asked how much of each Omicron lineage we would capture in England if we ranked IDs by their frequency in South Africa, and vice versa. We used the percentages displayed in the two countries’ composition plots to reconstruct cumulative coverage at each rank (Fig. 6 and Additional file 2).

**Fig. 6.**
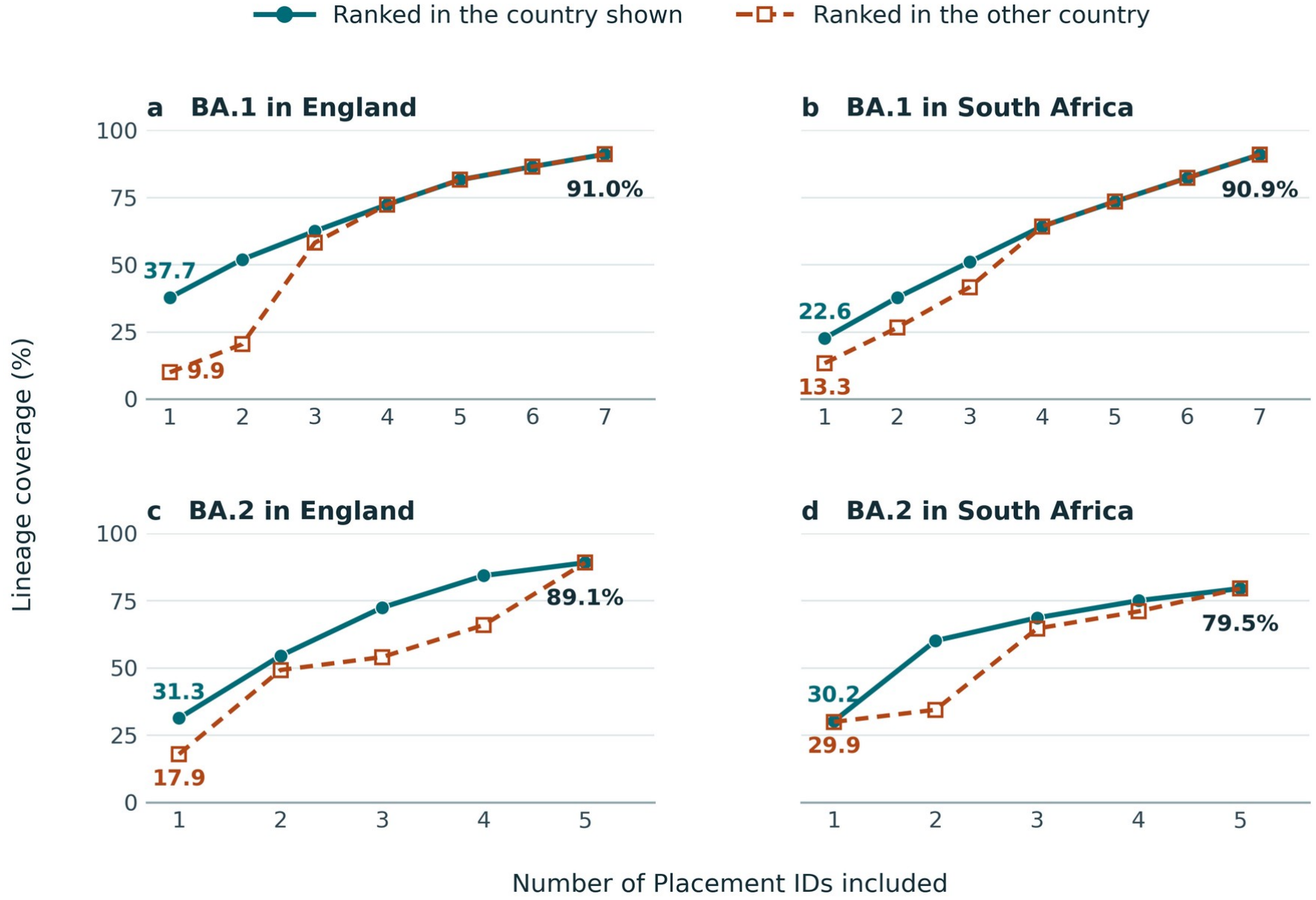
Coverage of Omicron lineages when placements are ranked in another country. **a–d** Each panel counts genomes in the country named above it. Circles add IDs in local frequency order. Squares add the same lineage’s IDs in the order observed in the other country. Curves coincide whenever the two rankings select the same set. Summed percentages are approximate because each input was rounded to one decimal place. The panels extend through the last consecutive rank with a labeled percentage in both countries.

In England, the two most common South African BA.1 IDs captured 20.4% of BA.1 genomes, compared with 51.9% for the two most common English IDs. At four IDs the lists contained the same placements, and the next three IDs appeared in the same order. Together, the seven IDs covered approximately 91.0% of BA.1 genomes in England and 90.9% in South Africa.

For BA.2, nearly identical coverage at the first rank concealed a larger difference at the second. In South Africa, England’s leading ID covered 29.9% of BA.2, close to the local leader’s 30.2%. Adding England’s second ID raised coverage to 34.4%, compared with 60.1% for the local pair. The five leading IDs were the same in both countries. They accounted for 89.1% of BA.2 genomes in England and 79.5% in South Africa.

### The most compact group of placements had the lowest precision

We selected placements by frequency, leaving their distances on the tree available for a separate comparison. At a tree-distance threshold of 0.001, the BA.1 placements formed two clusters in both countries and the BA.2 placements formed one in each. In England, the largest distance between BA.1 placements was 0.001886, nearly six times the corresponding distance for BA.2 (0.000328).

Among the six Omicron groups examined, South African BA.5 had the smallest diameter (0.000176) and the lowest precision (79.17%). The BA.1 placements in South Africa spanned almost ten times that distance, yet 99.37% of genomes at those positions belonged to BA.1 (Additional file 1, Table S4 and Figs. S7 and S8).

## Discussion

The practical value of a Placement ID is that it lets the definition of a group change while the record for each genome stays fixed. A laboratory can count two neighboring placements separately when comparing isolates and combine them when following a lineage. Both analyses use the same stored assignments. For a collection that grows over time, this means that a revised grouping can be applied to earlier samples by changing the list of IDs to count.

The choice of IDs depends on the measurement. Consider two lineages whose weekly counts are rising and falling. If each dominant ID captures the same fraction of its lineage near the crossover and includes few genomes from other lineages, the two ID counts will cross at about the same time as the lineage counts. Even a small fraction can preserve that ordering. Estimating frequency requires accounting for both the genomes missed and those included from other lineages. The BA.5 example shows how these errors can produce an overestimate even when the selected placements occupy a small region of the tree.

The distinction also matters when comparing populations. In England and South Africa, the same seven placements accounted for about nine in ten BA.1 genomes. An analysis restricted to the most common placement in South Africa would have counted fewer than one in ten BA.1 genomes in England. Thus, choosing a single local representative can obscure how much of a lineage the two populations share.

We used Pango labels across each observation period to identify the most frequent placements. The cross-country comparison measures the coverage of those rankings retrospectively. A prospective assessment would fix the placement list before the observation period and follow both coverage and precision as new samples accumulate. The difference matters most when the relative frequencies of placements change during replacement.

The bacterial comparisons illustrate a related issue of resolution. MLST, core gene profiles and SNP clusters summarize genetic variation at different scales [3–5, 20]. A high NMI is compatible with a common sequence type spanning several placements or with several rare types sharing one placement. Counts of these splits and merges would reveal where the classifications differ. The contrasts between *L. monocytogenes* and *S. pyogenes* make species-specific comparisons especially informative.

A shared reference makes these comparisons possible and sets their resolution. The same ID can encompass additional variation that a more densely sampled tree would distinguish. A useful record therefore includes the reference version alongside the ID. When a tree is revised, a set of genomes placed on both versions can establish which assignments remain comparable. This is a separate task from revising a lineage definition on an unchanged tree.

## Conclusions

KSSDstrain turns a phylogenetic placement into a reusable genome type. In three retrospective comparisons, counts of the dominant types placed each crossover within a week of the Pango estimate. Grouping additional types captured a much larger share of the Omicron lineages. Retaining the individual placements lets investigators choose that grouping after the genomes have been typed.

## Methods

### Study design

We compared bacterial classifications using the assemblies shared by each pair of methods and measured computational cost in a paired benchmark. We assessed lineage tracking retrospectively in SARS-CoV-2 genomes with both placement and lineage annotations. The unit of analysis was a genome for classification and a collection week for the timing of replacement.

### Construction of bacterial references

AllTheBacteria release 0.2 contained 1,932,812 assemblies assigned to 11,443 species in our analysis of GTDB release 214 (R214) [16–18, 25]. We removed the 74,202 assemblies in the release quality-control exclusion list, hq_set.removed_samples.tsv. We retained the species assignments and collection metadata for the remaining assemblies.

We used KSSD (*k*-mer subsequence space decomposition) to sketch each bacterial genome [14]. The file L3K10.shuf specifies a *k*-mer length of 20 and a sampling fraction of 1/4,096. We used the same subspace throughout the bacterial analysis. Within each species, we calculated pairwise Mash distances from the sketches [26], removed redundancy at a distance threshold of 0.001 and excluded genomes with infinite distances.

We retained species with at least 30 genomes after filtering. For larger collections we selected up to 2,000 genomes per species at random. We reindexed their sketches, computed distances with Kssdtree and built a neighbor-joining tree for each species [15, 27]. We saved each reference tree with its genome list and sketches.

### Species assignment and query placement

We constructed MarkerDB from the 402,709 bacterial and archaeal genomes in GTDB R214 [18, 25]. We combined the sketches of genomes within each species into a pangenome sketch and retained species-specific markers using the MetaKSSD procedure [19]. We used the release metadata for AllTheBacteria species assignments and the closest GTDB reference match for client-submitted assemblies.

For each species, quality-controlled assemblies outside its reference tree served as queries. We also processed reads from the Sequence Read Archive (SRA) [28] and client submissions. The client used kssdutils to generate compatible sketches locally. For read sets, we estimated species composition using MetaKSSD and MarkerDB. We required a supported species with an estimated relative abundance of at least 0.90 for placement. For client read sets below that threshold, the server returned a Krona visualization of the species profile [29].

We calculated a distance from the query to each genome in its reference tree, using Mash for assemblies [26] and the assembly- and alignment-free (AAF) distance for reads [30]. APPLES used this vector of distances to place each query on the fixed tree [9]. We recorded the inferred position as a Placement ID. Two queries received the same type when their IDs matched on the same reference tree.

### Database records and software requirements

We retained records with a collection date and location and removed placements flagged as potential errors by APPLES. We standardized geographic names and obtained coordinates using geopy. The web interface links a placement to its jplace record [31] for visualization in Interactive Tree of Life [32].

The client requires kssdutils and access to the placement server. The bacterial placement service uses compatible reference sketches, genome lists and trees. Read profiling additionally requires MarkerDB and MetaKSSD.

### Comparison with bacterial typing schemes

We selected five species, *A. baumannii, L. monocytogenes, S. pyogenes, Campylobacter_D jejuni* and *S. pneumoniae*. For MLST and cgMLST we sampled 5,000 query assemblies per species from AllTheBacteria. We used species-matched MLST schemes and excluded assemblies without a sequence type from the MLST comparison. We used chewBBACA to type 100 selected core genes per species and assigned one label to each distinct allelic profile. For the SNP cluster comparison we separately sampled 5,000 assemblies per species with cluster labels from NCBI Pathogen Detection [20].

For each species and comparator, we matched genomes by identifier and calculated NMI [21]. We divided the mutual information by the arithmetic mean of the two label entropies. A value of 1 indicates identical partitions up to relabeling. We report the unweighted mean across the five species for each comparator.

### Runtime and memory

We drew batches of 1, 10, 100 and 1,000 assemblies from the 5,000 *A. baumannii* queries. At each size, ten independent draws provided matched batches for the three methods. MLST used the abaumannii scheme, chewBBACA the 100-locus scheme and KSSDstrain the precomputed species reference. We measured wall-clock time and peak memory for each run. We divided each comparator’s mean time by the KSSDstrain mean for the same batch size.

### SARS-CoV-2 genomes and weekly frequencies

We calculated NMI for all genomes with both a placement on the SARS-CoV-2 reference tree and a Pango label. For the weekly analyses, we selected samples from Japan from 1 March to 31 May 2021, England from 1 January to 30 April 2022 and South Africa from 1 November 2021 to 1 July 2022. The focal lineages were R.1 and B.1.1.7 in Japan, BA.1 and BA.2 in England and BA.1, BA.2, BA.4 and BA.5 in South Africa [22–24].

Each Pango group included its exact label and labels beginning with that label followed by a dot. For example, the BA.1 group included BA.1 and its dot-delimited sublineages. For each collection week, we calculated the fraction of sampled genomes in each focal category and grouped the remainder as “Others”. We tabulated Pango groups and Placement ID groups separately.

Within each location, we identified the most frequent ID in each Pango group over the study interval. We compared the first week in which the incoming Pango group exceeded its predecessor with the corresponding week for their dominant IDs. We also compared R.1 and B.1.1.7 in Aichi, Yamanashi, Kanagawa, Saitama and Nagano, using the same two IDs in all five locations.

We determined crossover weeks from observed frequencies. For visualization, we fitted cubic polynomials to the weekly proportions. For the four-lineage comparison we fitted each category separately and normalized the fitted values within each week.

### Grouping placements and estimating lineage counts

Within each location and Pango group, we ranked IDs by the number of genomes carrying both labels. We selected the eight most frequent IDs in each group. If an ID appeared on more than one list in a location, we assigned it to the lineage with the largest number of genomes carrying that ID. We summed weekly counts for each list (Additional file 1, Tables S1–S3).

Let *L* be the number of genomes in a Pango group, *G* the number carrying one of the selected IDs and *M* the number satisfying both conditions. Coverage is *M* / *L*. Precision is *M* / *G*, which weights each ID by the number of genomes carrying it. For a common ID set and observation period, dividing coverage by precision gives *G* / *L*. We estimated the percentage difference between the two totals as 100 × (coverage / precision − 1) from the reported percentages.

### Comparison of frequency rankings between countries

For BA.1 and BA.2, we applied the ID ranking from England to the percentages in South Africa and repeated the comparison in the opposite direction. At each rank we added the percentage of the target lineage represented by that ID in the country being evaluated. We compared each sum with the coverage obtained by selecting the same number of IDs in local rank order.

We included every consecutive rank for which the composition plots in both countries gave an individual percentage, through rank seven for BA.1 and rank five for BA.2 (Additional file 1, Figs. S3 and S5). The percentages were rounded to one decimal place before summation. Additional file 2 gives the input percentages, ranks and cumulative sums. Additional file 3 contains the analysis and plotting code. This calculation estimates within-lineage coverage. Estimating precision for the transferred rankings would also require counts from outside each lineage.

### Distances among placements

For each Omicron group we identified the most recent common ancestral edge of the selected placements and calculated pairwise tree distances. The diameter was the largest pairwise distance in a group. We applied single-linkage clustering at thresholds of 0.0002, 0.0005 and 0.001 and report cluster counts at 0.001 (Additional file 1, Table S4).

### Manuscript preparation

We used ChatGPT (OpenAI) to assist with manuscript drafting and editing, reference checks, preparation of Figs. 1, 5 and 6 and code for calculations from tabulated and plotted percentages.

## Supporting information

Additional file 2. Cumulative coverage of BA.1 and BA.2

Additional file 3. Source data and code for aggregate comparisons

## Data and code availability

Bacterial assemblies and metadata are available from AllTheBacteria release 0.2 [16, 17], GTDB release 214 [18, 25] and NCBI Pathogen Detection [20]. The component tools are KSSD, Kssdtree, MetaKSSD and APPLES [33–36].

The KSSDstrain web interface provides access to placement records [37]. The [KSSDstrain GitHub repository](https://github.com/yhlink/KSSDstrain) contains scripts for bacterial reference construction and phylogenetic placement, comparison code and the paired classification labels underlying Fig. 2 [38].

## Supplementary material

**Additional file 1. Regional lineage dynamics and reference tree distances** (Additional_file_1.pdf). Figures S1–S9 and Tables S1–S4 give the weekly trajectories, composition of the Pango groups, selected placements, regional crossover weeks and tree distances.

**Additional file 2. Cumulative coverage of BA.1 and BA.2 in England and South Africa** (Additional_file_2.csv). Each row gives the rank and frequency of one ID in both countries, the cumulative coverage in the evaluation country under each ranking and the source figure for the evaluation percentages.

**Additional file 3. Source data and code for the aggregate comparisons** (Additional_file_3.zip). The archive contains two input tables, a Python script, package versions and instructions to reproduce Figs. 1, 5 and 6, Additional file 2 and the estimated differences in lineage counts.

## References

1. Rambaut A, Holmes EC, O’Toole Á, Hill V, McCrone JT, Ruis C, et al. A dynamic nomenclature proposal for SARS-CoV-2 lineages to assist genomic epidemiology. Nat Microbiol. 2020;5:1403–1407.

2. Colquhoun R, Hinrichs AS, Hill V, Ruis C, Roemer C, Pybus OG, et al. A generalized lineage nomenclature for viral genomic epidemiology. Nat Microbiol. 2026;11:2901–2910.

3. Maiden MC, Bygraves JA, Feil E, Morelli G, Russell JE, Urwin R, et al. Multilocus sequence typing: a portable approach to the identification of clones within populations of pathogenic microorganisms. Proc Natl Acad Sci USA. 1998;95:3140–3145.

4. Silva M, Machado MP, Silva DN, Rossi M, Moran-Gilad J, Santos S, et al. chewBBACA: A complete suite for gene-by-gene schema creation and strain identification. Microb Genom. 2018;4:e000166.

5. Zhou Z, Charlesworth J, Achtman M. HierCC: a multi-level clustering scheme for population assignments based on core genome MLST. Bioinformatics. 2021;37:3645–3646.

6. Lees JA, Harris SR, Tonkin-Hill G, Gladstone RA, Lo SW, Weiser JN, et al. Fast and flexible bacterial genomic epidemiology with PopPUNK. Genome Res. 2019;29:304–316.

7. Zhao B, Lees JA, Wu H, Yang C, Falush D. Genealogical inference and more flexible sequence clustering using iterative-PopPUNK. Genome Res. 2023;33:988–998.

8. Matsen FA, Kodner RB, Armbrust EV. pplacer: linear time maximum-likelihood and Bayesian phylogenetic placement of sequences onto a fixed reference tree. BMC Bioinformatics. 2010;11:538.

9. Balaban M, Sarmashghi S, Mirarab S. APPLES: Scalable distance-based phylogenetic placement with or without alignments. Syst Biol. 2020;69:566–578.

10. Sahl JW, Schupp JM, Rasko DA, Colman RE, Foster JT, Keim P. Phylogenetically typing bacterial strains from partial SNP genotypes observed from direct sequencing of clinical specimen metagenomic data. Genome Med. 2015;7:52.

11. Czech L, Stamatakis A. Scalable methods for analyzing and visualizing phylogenetic placement of metagenomic samples. PLoS One. 2019;14:e0217050.

12. Turakhia Y, Thornlow B, Hinrichs AS, De Maio N, Gozashti L, Lanfear R, et al. Ultrafast Sample placement on Existing tRees (UShER) enables real-time phylogenetics for the SARS-CoV-2 pandemic. Nat Genet. 2021;53:809–816.

13. de Bernardi Schneider A, Su M, Hinrichs AS, Wang J, Amin H, Bell J, et al. SARS-CoV-2 lineage assignments using phylogenetic placement/UShER are superior to pangoLEARN machine-learning method. Virus Evol. 2024;10:vead085.

14. Yi H, Lin Y, Lin C, Jin W. Kssd: sequence dimensionality reduction by k-mer substring space sampling enables real-time large-scale datasets analysis. Genome Biol. 2021;22:84.

15. Yang H, Lu X, Chang J, Chang Q, Zheng W, Chen Z, et al. Kssdtree: an interactive Python package for phylogenetic analysis based on sketching technique. Bioinformatics. 2024;40:btae566.

16. Hunt M, Lima L, Shen W, Lees J, Iqbal Z. AllTheBacteria – all bacterial genomes assembled, available and searchable. bioRxiv. 2024. 10.1101/2024.03.08.584059.

17. AllTheBacteria. Release history. Release 0.2. https://allthebacteria.org/docs/release_history/. Accessed 14 Dec 2026.

18. Parks DH, Chuvochina M, Rinke C, Mussig AJ, Chaumeil PA, Hugenholtz P. GTDB: an ongoing census of bacterial and archaeal diversity through a phylogenetically consistent, rank normalized and complete genome-based taxonomy. Nucleic Acids Res. 2022;50:D785–D794.

19. Yi H, Lu X, Chang Q. MetaKSSD: boosting the scalability of the reference taxonomic marker database and the performance of metagenomic profiling using sketch operations. Nat Comput Sci. 2025;5:884–897.

20. National Center for Biotechnology Information. NCBI Pathogen Detection. Isolates Browser documentation. https://www.ncbi.nlm.nih.gov/pathogens/pathogens_help/. Accessed 14 Dec 2026.

21. Vinh NX, Epps J, Bailey J. Information theoretic measures for clusterings comparison: variants, properties, normalization and correction for chance. J Mach Learn Res. 2010;11:2837–2854.

22. Hirotsu Y, Omata M. SARS-CoV-2 B.1.1.7 lineage rapidly spreads and replaces R.1 lineage in Japan: serial and stationary observation in a community. Infect Genet Evol. 2021;95:105088.

23. Elliott P, Eales O, Steyn N, Tang D, Bodinier B, Wang H, et al. Twin peaks: The Omicron SARS-CoV-2 BA.1 and BA.2 epidemics in England. Science. 2022;376:eabq4411.

24. Tegally H, Moir M, Everatt J, Giovanetti M, Scheepers C, Wilkinson E, et al. Emergence of SARS-CoV-2 Omicron lineages BA.4 and BA.5 in South Africa. Nat Med. 2022;28:1785–1790.

25. Genome Taxonomy Database. Statistics for release 214. https://gtdb.ecogenomic.org/stats/r214. Accessed 14 Dec 2026.

26. Ondov BD, Treangen TJ, Melsted P, Mallonee AB, Bergman NH, Koren S, et al. Mash: fast genome and metagenome distance estimation using MinHash. Genome Biol. 2016;17:132.

27. Saitou N, Nei M. The neighbor-joining method: a new method for reconstructing phylogenetic trees. Mol Biol Evol. 1987;4:406–425.

28. Leinonen R, Sugawara H, Shumway M, International Nucleotide Sequence Database Collaboration. The Sequence Read Archive. Nucleic Acids Res. 2011;39:D19–D21.

29. Ondov BD, Bergman NH, Phillippy AM. Interactive metagenomic visualization in a Web browser. BMC Bioinformatics. 2011;12:385.

30. Fan H, Ives AR, Surget-Groba Y, Cannon CH. An assembly and alignment-free method of phylogeny reconstruction from next-generation sequencing data. BMC Genomics. 2015;16:522.

31. Matsen FA, Hoffman NG, Gallagher A, Stamatakis A. A format for phylogenetic placements. PLoS One. 2012;7:e31009.

32. Letunic I, Bork P. Interactive Tree of Life (iTOL) v6: recent updates to the phylogenetic tree display and annotation tool. Nucleic Acids Res. 2024;52:W78–W82.

33. Yi H. KSSD source code. GitHub. https://github.com/yhg926/public_kssd. Accessed 14 Dec 2026.

34. Kssdtree developers. Kssdtree source code. GitHub. https://github.com/yhlink/kssdtree. Accessed 14 Dec 2026.

35. MetaKSSD developers. MetaKSSD source code. GitHub. https://github.com/yhg926/MetaKSSD. Accessed 14 Dec 2026.

36. APPLES developers. APPLES source code. GitHub. https://github.com/balabanmetin/apples. Accessed 14 Dec 2026.

37. KSSDstrain web interface. http://www.metakssdcoabundance.link/kssdstrain/home.

38. KSSDstrain. Bacterial analysis scripts and benchmark data. GitHub. https://github.com/yhlink/KSSDstrain. Committ3531ab2. Accessed 15 Dec 2026.

