## Additional file 1. Figures S1-S9 and Tables S1-S4 for "KSSDstrain links genome typing to lineage tracking through phylogenetic placement"

#### Japan, 1 March to 31 May 2021

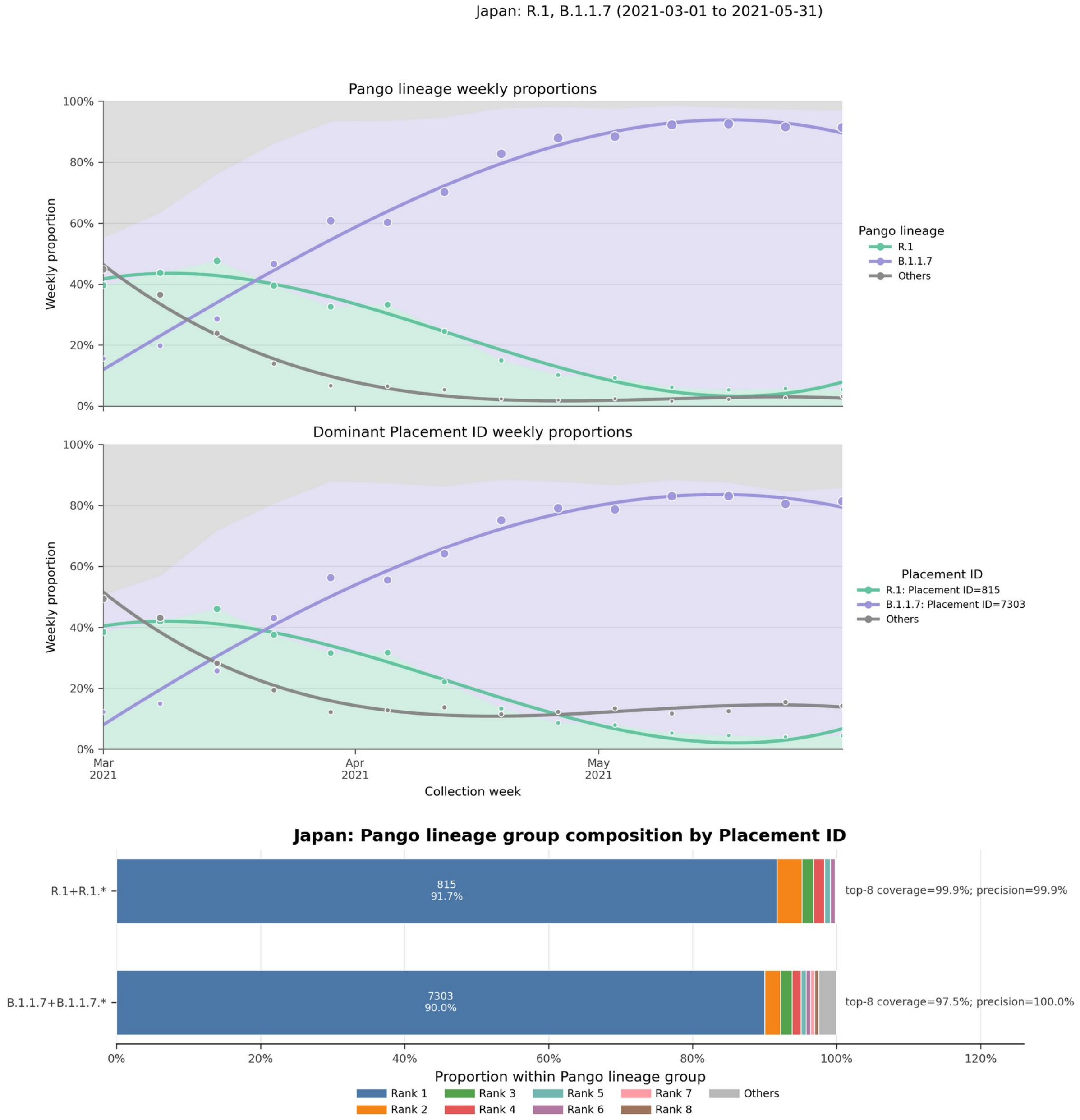



**Supplementary Fig. S1. The two dominant Placement IDs in Japan.** The upper two panels show weekly proportions for Pango groups and their dominant IDs, which represented at least 90% of each lineage. Points represent observations and lines show cubic fits. The bars rank IDs within each lineage over the study period. In these bars, gray represents IDs outside the eight most frequent. In the week of 22 March, B.1.1.7 overtook R.1 and ID 7303 overtook ID 815.

### Japan, grouped Placement IDs

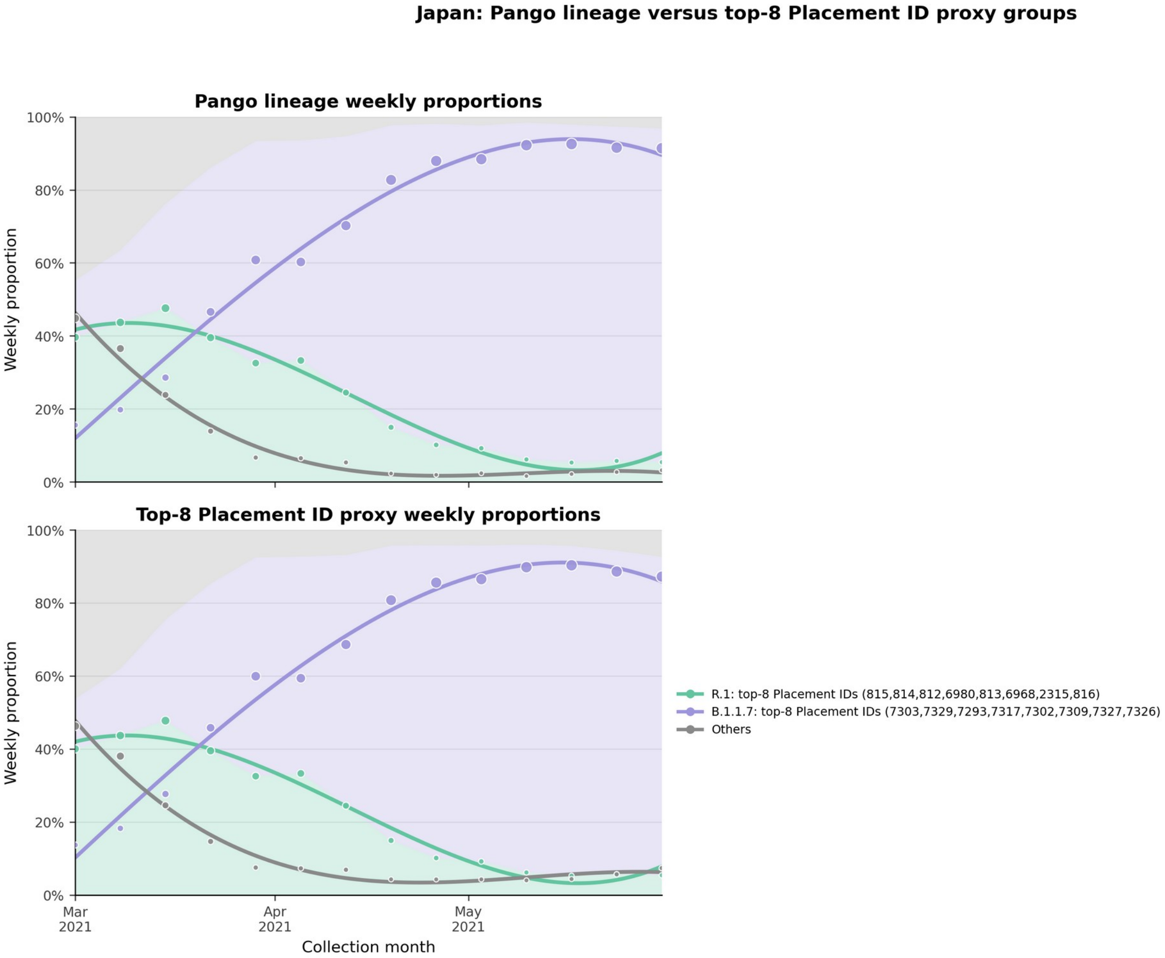



**Supplementary Fig. S2. Weekly frequencies of R.1 and B.1.1.7 in Japan.** Points show the proportion of sampled genomes assigned to each Pango group (top) or its associated IDs (bottom). The lines are cubic fits. In each panel, “Others” includes all genomes outside the displayed categories. Pango R.1 reached 47.6% in the week of 15 March. B.1.1.7 reached 92.6% in the week of 17 May.

**Supplementary Table S1. Placement IDs assigned to each lineage in Japan**

| Lineage | Dominant ID | IDs included in the weekly counts |
| --- | ---: | --- |
| R.1 | 815 | 815, 814, 812, 6980, 813, 6968, 2315, 816 |
| B.1.1.7 | 7303 | 7303, 7329, 7293, 7317, 7302, 7309, 7327, 7326 |

The eight most frequent IDs covered 99.94% of R.1 and 97.51% of B.1.1.7 genomes. Weighted precision was 99.89% and 99.99%, respectively.

### England, 1 January to 30 April 2022

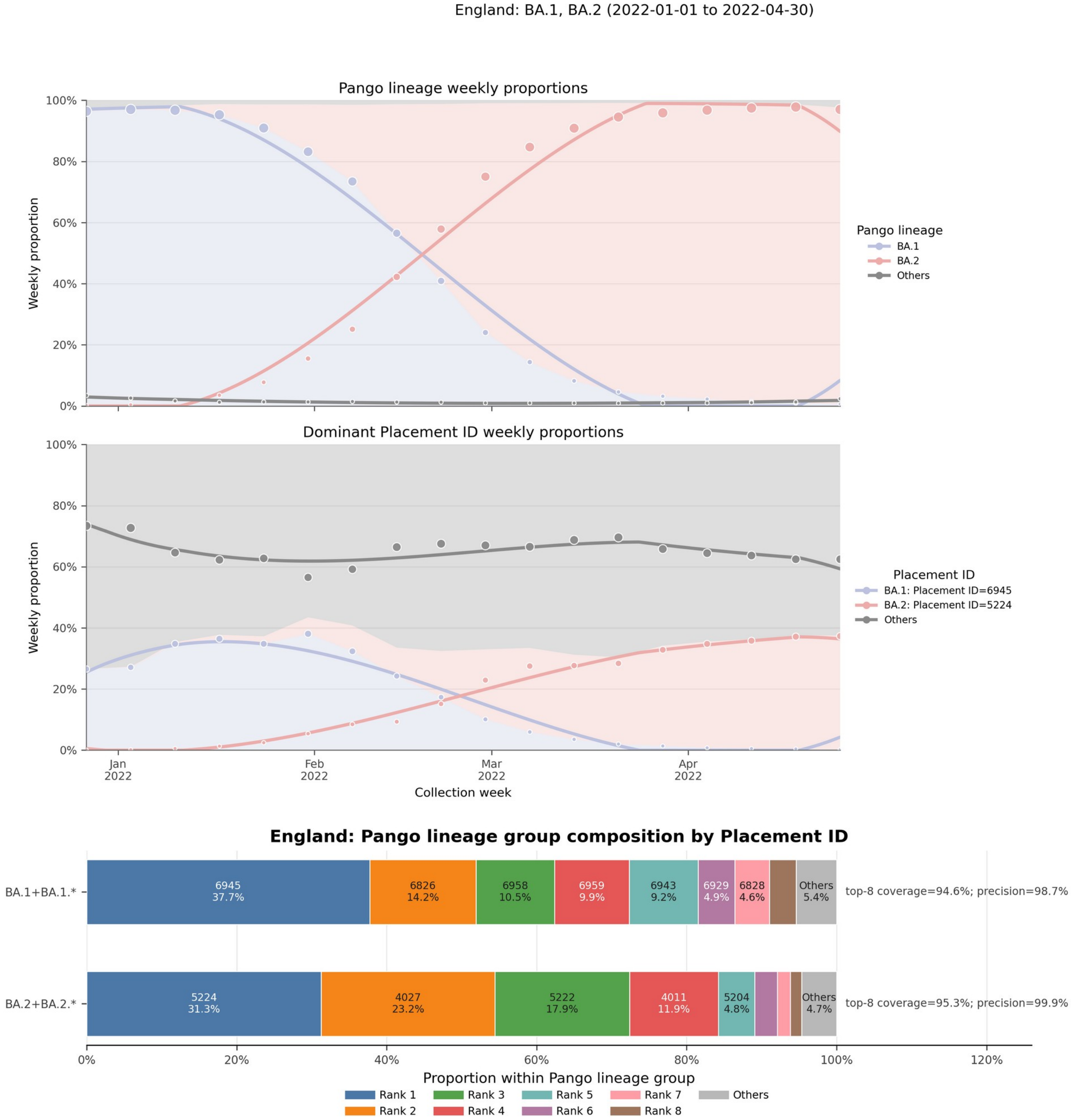


**Supplementary Fig. S3. A single ID captured about one-third of each Omicron lineage in England.** The first two panels show weekly observations and cubic fits. BA.2 overtook BA.1 in the week of 21 February. The dominant IDs crossed in the week of 28 February. In the lower chart, the widths of the colored segments give the fraction of each lineage assigned to the first eight IDs in descending order. Gray marks the remaining IDs. The percentages at the first seven BA.1 ranks and first five BA.2 ranks are the English inputs to Fig. 6 of the main text.

### England, grouped Placement IDs

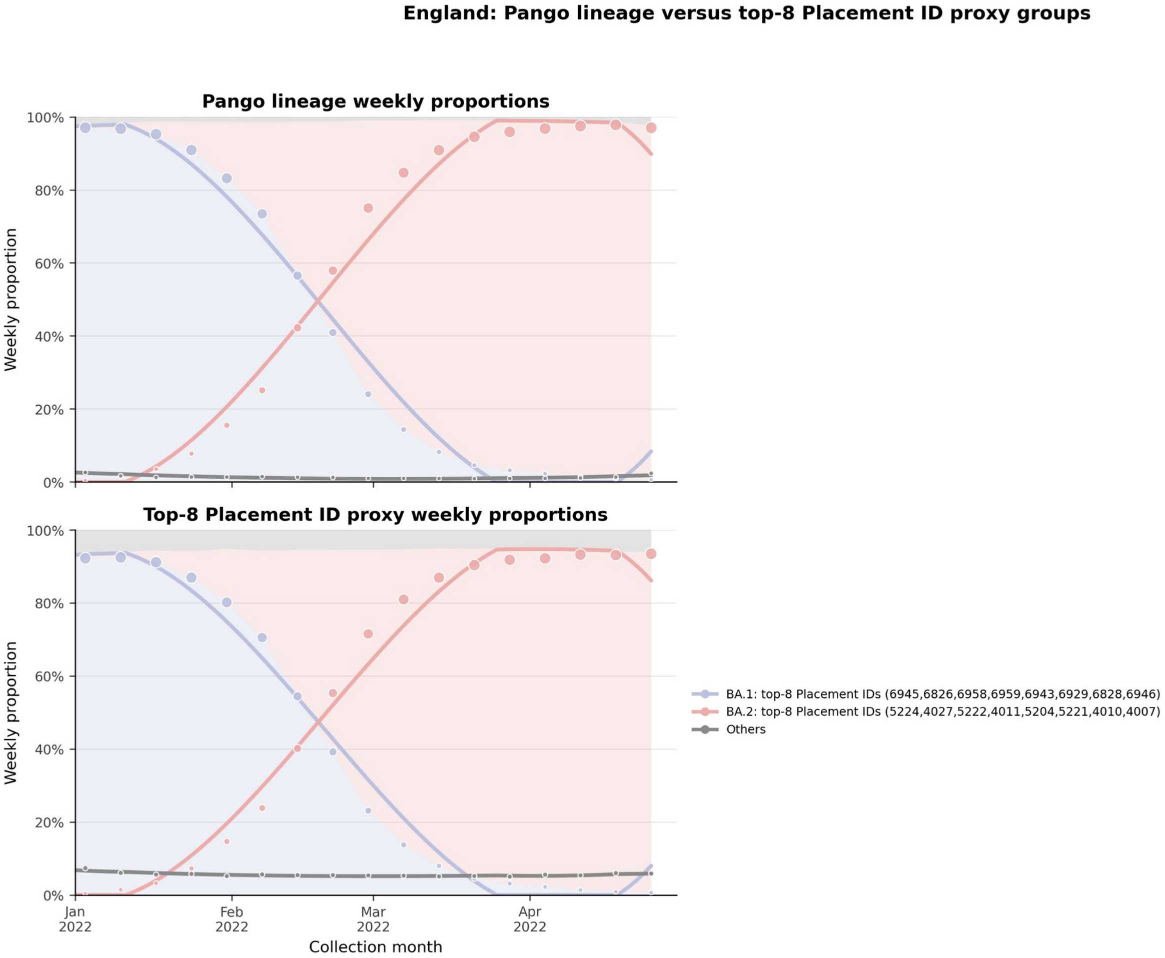


**Supplementary Fig. S4. Weekly frequencies of BA.1 and BA.2 in England.** The top panel groups genomes by Pango label and the bottom panel groups them by the IDs in Supplementary Table S2. The gray series includes all remaining genomes in each panel. Observed BA.1 frequency peaked at 97.0% in the week of 3 January. BA.2 reached 97.8% in the week of 18 April. Lines are cubic fits.

**Supplementary Table S2. Placement IDs assigned to each lineage in England**

| Lineage | Dominant ID | IDs included in the weekly counts |
| --- | ---: | --- |
| BA.1 | 6945 | 6945, 6826, 6958, 6959, 6943, 6929, 6828, 6946 |
| BA.2 | 5224 | 5224, 4027, 5222, 4011, 5204, 5221, 4010, 4007 |

The two sets of IDs covered 94.60% and 95.34% of BA.1 and BA.2 genomes, respectively. Weighted precision was 98.73% for BA.1 and 99.91% for BA.2.

### South Africa, 1 November 2021 to 1 July 2022

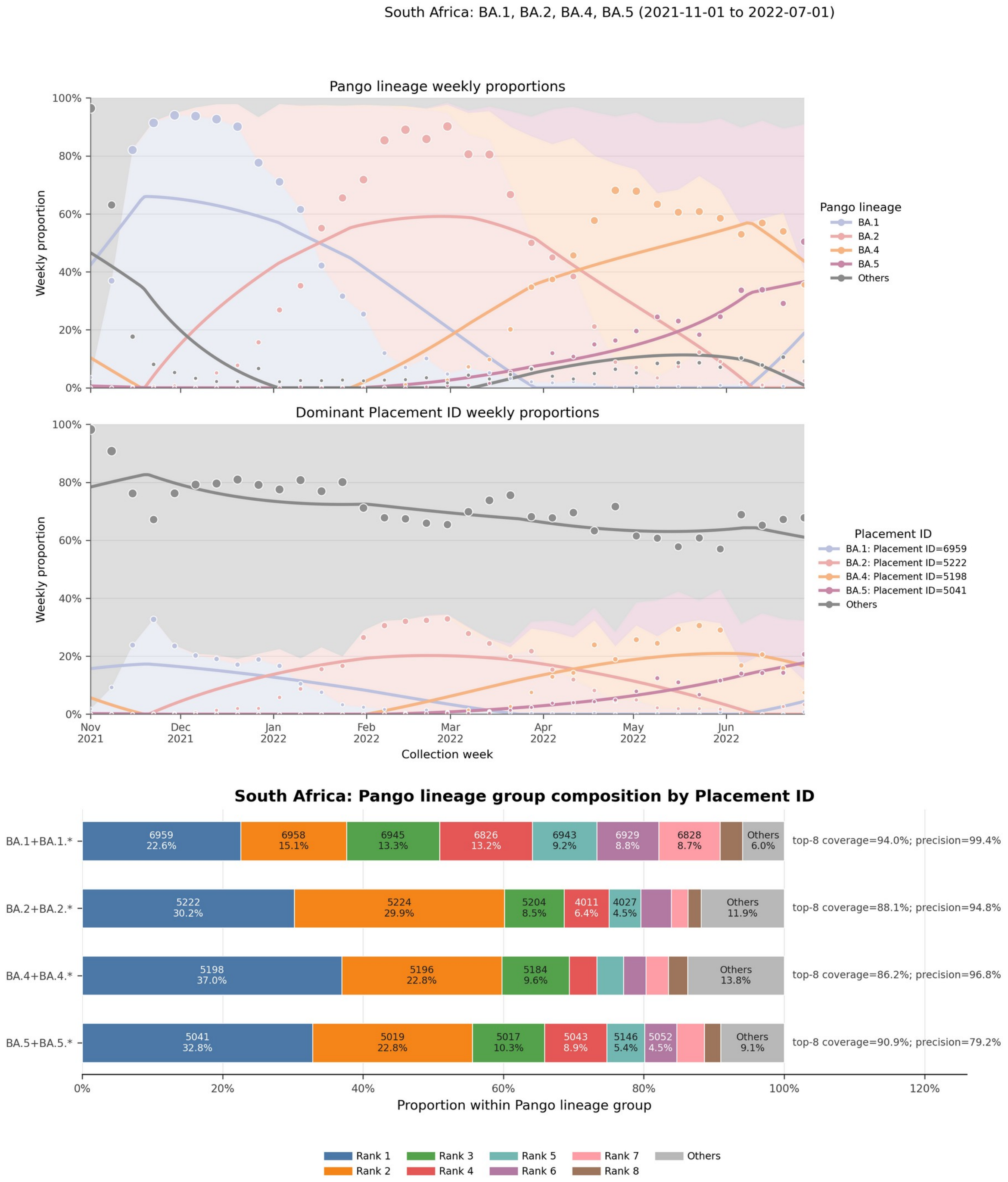



**Supplementary Fig. S5. The four dominant IDs captured a minority of each lineage in South Africa.** The top two panels show weekly Pango and dominant-ID frequencies. Observed frequencies are plotted as points. Cubic fits smooth the short peaks. The bars below show the rank composition within each Pango group. The most frequent ID accounted for 22.6% of BA.1, 30.2% of BA.2, 37.0% of BA.4 and 32.8% of BA.5. The labeled BA.1 and BA.2 percentages are the South African inputs to Fig. 6 of the main text.

### South Africa, grouped Placement IDs

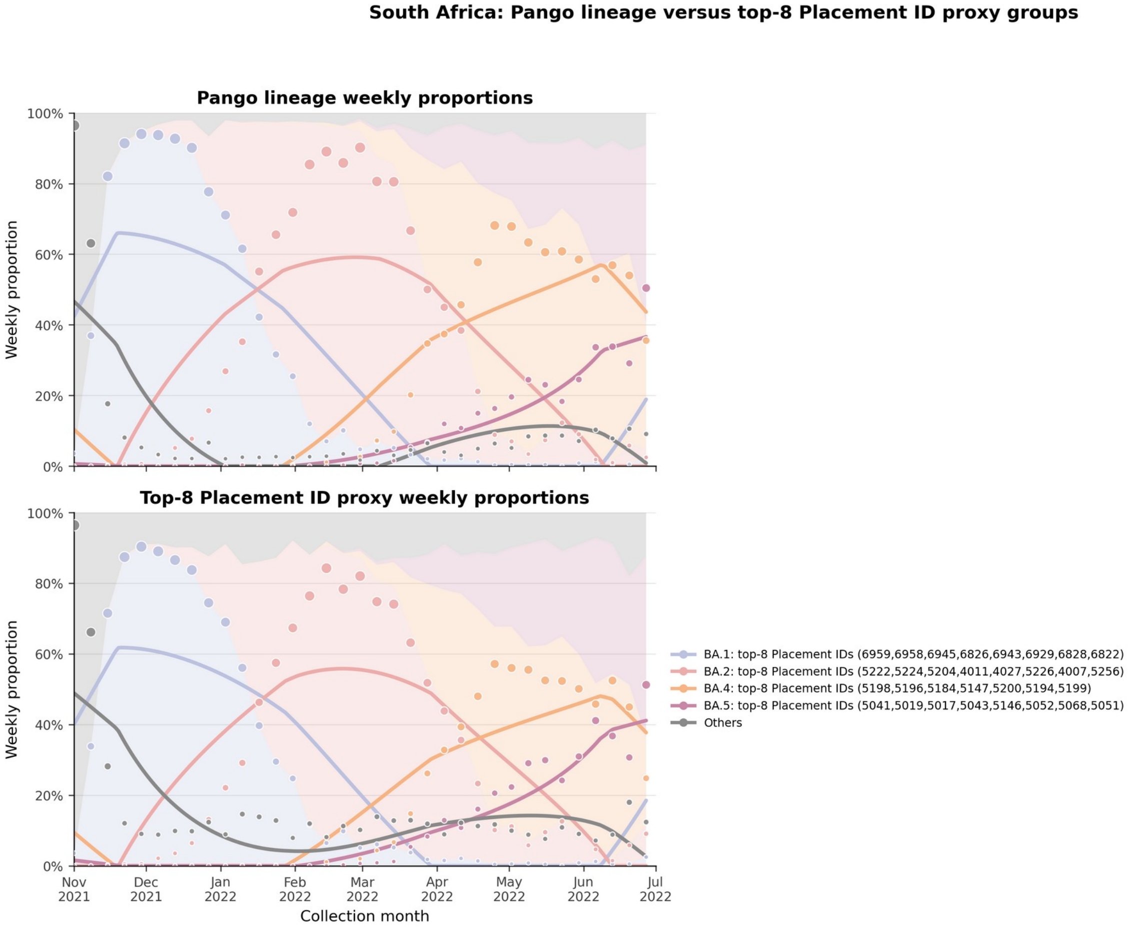



**Supplementary Fig. S6. Successive changes in the most frequent Omicron lineage in South Africa.** The points show weekly observations. Lines are cubic fits normalized within each week. BA.1 peaked at 94.0% in the week of 29 November 2021, BA.2 at 90.2% in the week of 28 February 2022 and BA.4 at 68.1% in the week of 25 April 2022. BA.5 reached 50.4% in the final week, beginning 27 June 2022.

**Supplementary Table S3. Placement IDs assigned to each lineage in South Africa**

| Lineage | Dominant ID | IDs included in the weekly counts |
| --- | ---: | --- |
| BA.1 | 6959 | 6959, 6958, 6945, 6826, 6943, 6929, 6828, 6822 |
| BA.2 | 5222 | 5222, 5224, 5204, 4011, 4027, 5226, 4007, 5256 |
| BA.4 | 5198 | 5198, 5196, 5184, 5147, 5200, 5194, 5199 |
| BA.5 | 5041 | 5041, 5019, 5017, 5043, 5146, 5052, 5068, 5051 |

Each ID contributes to one lineage in a given setting. The BA.4 series contains seven IDs. The composition chart in Supplementary Fig. S5 displays the eight highest ranks.

### Tree distances among the selected placements

**a England, BA.1**

**b England, BA.2**

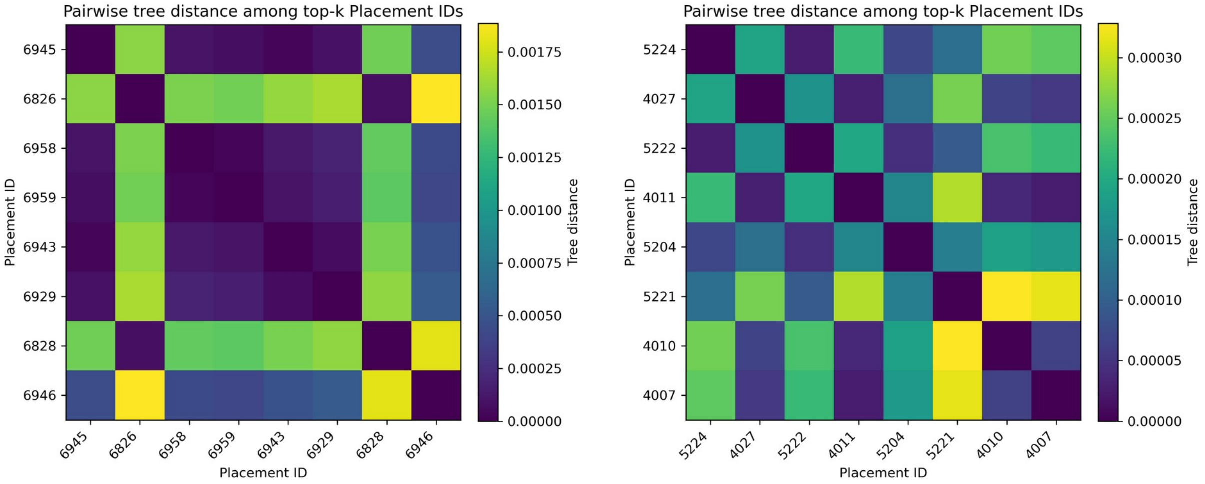


**Supplementary Fig. S7. Pairwise tree distances in England.** Rows and columns identify the same placements, ordered by their frequency within the lineage. The color scale is specific to each matrix. The BA.1 group split into two clusters at the 0.001 cutoff. The BA.2 group formed a single cluster. Absolute distances can be compared using the diameters below.

**Supplementary Table S4. Distribution of Omicron placements on the reference tree**

| Location | Lineage | IDs | MRCA edge | Diameter | Clusters |
| --- | --- | ---: | ---: | ---: | ---: |
| England | BA.1 | 8 | 6966 | 0.00188555 | 2 |
| England | BA.2 | 8 | 5224 | 0.00032831 | 1 |
| South Africa | BA.1 | 8 | 6966 | 0.00171297 | 2 |
| South Africa | BA.2 | 8 | 5256 | 0.00037596 | 1 |
| South Africa | BA.4 | 7 | 5200 | 0.00057497 | 1 |
| South Africa | BA.5 | 8 | 5146 | 0.00017608 | 1 |

MRCA denotes the most recent common ancestral edge of the assigned placements. Diameter is the maximum pairwise tree distance. Cluster counts refer to single linkage at a distance threshold of 0.001. Each location–lineage combination has its own set of IDs.

Seven of the eight BA.1 IDs occurred in both England and South Africa. The first seven IDs were the same in both lists, with different ranks. The eighth was 6946 in England and 6822 in South Africa. For BA.2, the English list included 5221 and 4010, while the South African list included 5226 and 5256. Six BA.2 IDs were shared, including all five leading IDs. The percentage for the sixth shared ID, 4007, was unlabeled in both plots.

### Omicron placements in South Africa

**a BA.1**

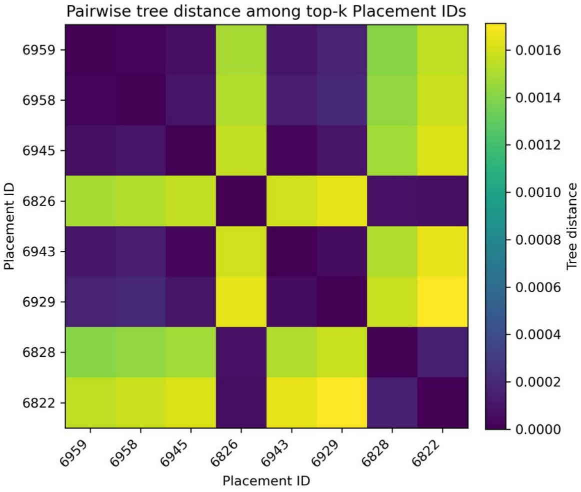


**b BA.2**

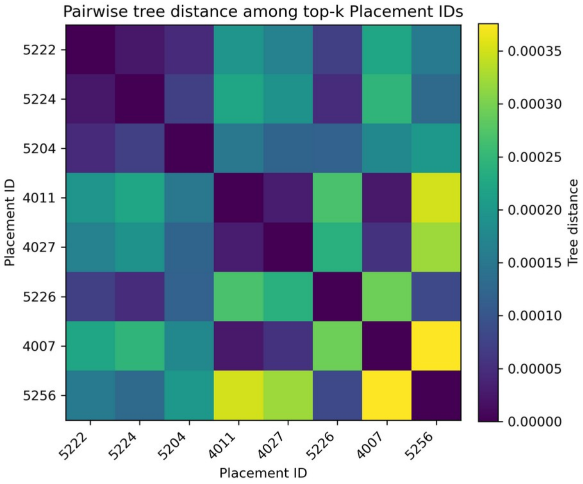


**c BA.4**

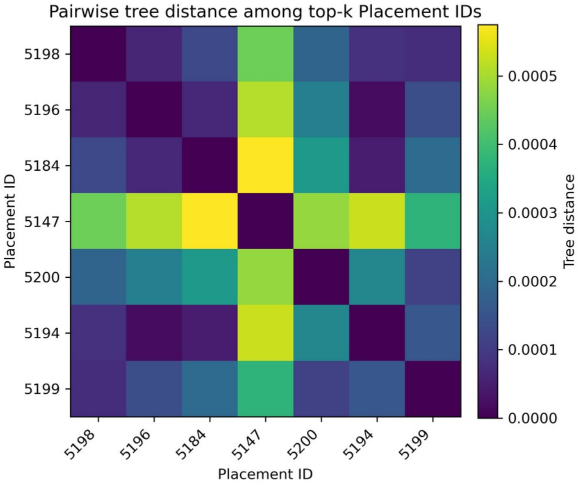


**d BA.5**

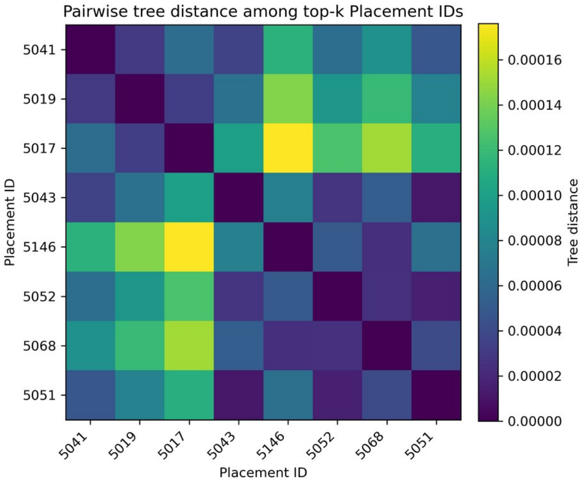


**Supplementary Fig. S8. Pairwise tree distances in South Africa.** The color scale is specific to each panel. At a cutoff of 0.001, BA.1 separated into two clusters, whereas BA.2, BA.4 and BA.5 each formed one. The BA.4 matrix contains seven assigned IDs. BA.5 had the smallest diameter, although its IDs also included the largest fraction of genomes from other Pango groups.

### Regional timing in Japan

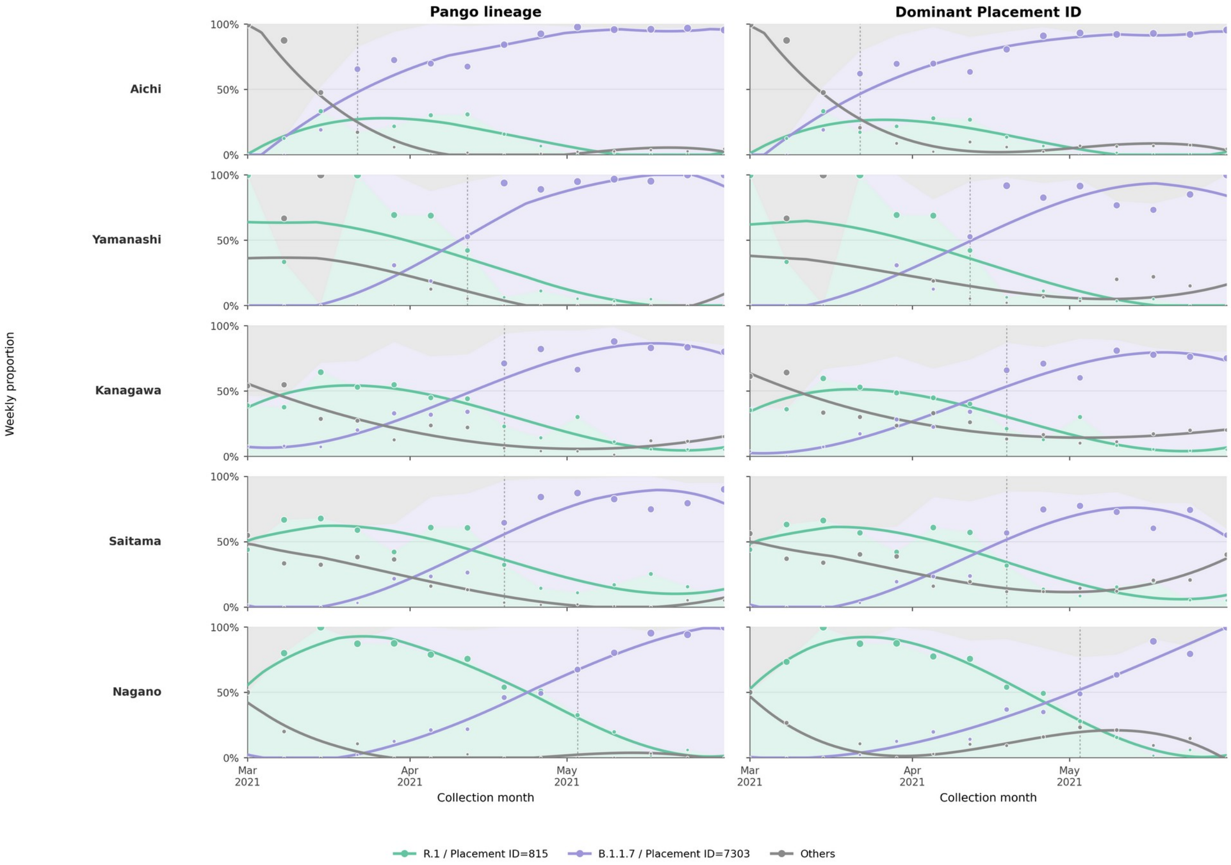


**Supplementary Fig. S9. Timing of lineage replacement in five locations in Japan.** Each row compares the Pango groups (left) and the corresponding dominant IDs (right). Vertical dotted lines mark the first week in which the incoming group exceeded its predecessor. The week differed among locations, with the earliest crossover in Aichi and the latest in Nagano. The two classifications agreed at every location.

The R.1 and B.1.1.7 assignments use the same dominant IDs, 815 and 7303, in all five rows. Figure 4 of the main text summarizes these observations by collection week.
