## Additional file 3. Source data and code for aggregate comparisons for "KSSDstrain links genome typing to lineage tracking through phylogenetic placement": README.md

# Additional file 3

## Reproducing the aggregate comparisons and figures

This supplement accompanies *KSSDstrain links genome typing to lineage tracking through phylogenetic placement*. It contains the source data and plotting code for Figs. 1, 5 and 6 and the three reported differences between grouped and Pango counts. It covers the calculations from summary values. The KSSDstrain implementation and sample-level analyses are separate.

## Running the script

We tested the code in Python 3.12.16. From the extracted directory, install the packages in an isolated environment and run the script.

```sh
python -m pip install -r requirements.txt
python reproduce.py
```

The script creates the directory `output` with the three graphics in PDF and PNG formats and a fresh copy of Additional_file_2.csv. It prints the estimated relative count differences for BA.1 and BA.2 in England and BA.5 in South Africa.

## Inputs

- `group_metrics.csv` contains the percentages shown in Fig. 5 and the weekly ID lists in Additional file 1, Tables S1–S3. The South African BA.4 plot displays eight ranks. The weekly list contains seven IDs. The script excludes BA.4 from the count difference examples.
- `rank_frequencies.csv` contains the percentages labeled in Additional file 1, Figs. S3 and S5. It includes seven consecutive BA.1 ranks and five BA.2 ranks for each country. Percentages use all genomes in the indicated Pango group within the country and study period as the denominator.

## Reading Additional file 2

In each row, the ranking country determines which placement is added next. The evaluation country supplies both sets of percentages used for the cumulative comparison. Source order follows the ranking country and local order follows the evaluation country. The vertical separation in Fig. 6 measures how much coverage changes when using a different ordering. Summed percentages reflect rounding of each input to one decimal place. These summaries measure coverage within a lineage. They provide no estimate of precision for ranks imported from the other country.
