## Additional file 3. Source data and code for aggregate comparisons for "KSSDstrain links genome typing to lineage tracking through phylogenetic placement": reproduce.py

```
"""Reproduce the aggregate comparisons and Figs. 1, 5 and 6.

The two CSV inputs contain reported percentages. No genome data are read.
Run with Python 3 and the versions in requirements.txt, or compatible versions.
"""
from itertools import accumulate
from pathlib import Path
from decimal import Decimal
import csv

import matplotlib as mpl
mpl.use("Agg")
import matplotlib.pyplot as plt
from matplotlib.lines import Line2D
import numpy as np

ROOT = Path(__file__).resolve().parent
dest = ROOT / "output"
dest.mkdir(exist_ok=True)

# Read the displayed percentages as integer tenths to avoid cumulative rounding.
labels = {}
with (ROOT / "rank_frequencies.csv").open(encoding="utf-8", newline="") as source:
    for row in csv.DictReader(source):
        key = (row["country"], row["lineage"])
        frequencies = labels.setdefault(key, {})
        placement = int(row["placement_id"])
        assert int(row["rank"]) == len(frequencies) + 1
        assert placement not in frequencies
        frequencies[placement] = int(Decimal(row["within_lineage_pct"]) * 10)
for frequencies in labels.values():
    values = list(frequencies.values())
    assert values == sorted(values, reverse=True)

# Pooled count error follows from G/L = coverage/precision. For BA.4, the
# composition plot displays eight IDs and the weekly series contains seven.
# The calculated differences below use only the three paper examples.
subjects = []
examples = {("England", "BA.1"), ("England", "BA.2"), ("South Africa", "BA.5")}
with (ROOT / "group_metrics.csv").open(encoding="utf-8", newline="") as source:
    for row in csv.DictReader(source):
        country, lineage = row["country"], row["lineage"]
        dominant = float(row["dominant_coverage_pct"])
        coverage = float(row["ranked_group_coverage_pct"])
        precision = float(row["ranked_group_precision_pct"])
        ids = [int(s) for s in row["weekly_ids"].split(", ")]
        if (country, lineage) in labels:
            known = list(labels[country, lineage])
            assert ids[:len(known)] == known
            assert labels[country, lineage][known[0]] == round(dominant * 10)
        subjects.append((country, lineage, dominant, coverage, precision, ids))
        if (country, lineage) in examples:
            relative_error = 100 * (coverage / precision - 1)
            print(f"{country} {lineage} grouped count relative to Pango: {relative_error:+.1f}%")


# Apply the ranking from one country to the displayed frequencies in the other.
cs = ['England', 'South Africa']
ls = ['BA.1', 'BA.2']
data = {}
with open(dest / 'Additional_file_2.csv', 'w', encoding='utf-8', newline='') as f:
    w = csv.writer(f)
    w.writerow(['lineage', 'ranking_country', 'evaluation_country', 'rank_in_source', 'placement_id', 'rank_in_evaluation_country', 'within_lineage_pct_in_source', 'within_lineage_pct_in_evaluation_country', 'cumulative_pct_source_order_in_evaluation_country', 'cumulative_pct_local_order_in_evaluation_country', 'evaluation_figure'])
    for line in ls:
        assert set(labels[cs[0], line]) == set(labels[cs[1], line])
        for i, source in enumerate(cs):
            target = cs[1 - i]
            src = labels[source, line]
            tgt = labels[target, line]
            local = list(accumulate(tgt.values()))
            trans = list(accumulate((tgt[j] for j in src)))
            assert local[-1] == trans[-1]
            data[line, target] = (np.array(local) / 10, np.array(trans) / 10)
            for j, placement in enumerate(src):
                w.writerow([line, source, target, j + 1, placement, list(tgt).index(placement) + 1, *[f'{v / 10:.1f}' for v in (src[placement], tgt[placement], trans[j], local[j])], 'S3' if target == 'England' else 'S5'])


# Figure 6. Local and cross-country cumulative coverage.
mpl.rcParams.update({'font.family': 'DejaVu Sans', 'font.size': 8.8, 'pdf.fonttype': 42, 'axes.spines.right': False, 'axes.spines.top': False, 'xtick.color': '#334956', 'ytick.color': '#334956'})
C = '#006C78'
D = '#B24718'
ink = '#152E38'
fig, axs = plt.subplots(2, 2, figsize=(6.7, 4.58), sharex=False, sharey=True)
fig.subplots_adjust(left=0.107, right=0.97, top=0.85, bottom=0.12, hspace=0.5, wspace=0.29)
for idx, (a, (lin, co)) in enumerate(zip(axs.flat, [(l, c) for l in ls for c in cs])):
    loc, alt = data[lin, co]
    x = np.arange(1, len(loc) + 1)
    a.set_ylim(0, 100)
    a.set_xlim(0.68, len(loc) + 0.68)
    a.set_xticks(x)
    a.set_yticks(range(0, 101, 25))
    a.grid(axis='y', linewidth=0.55, color='#DDE6E8')
    a.set_axisbelow(True)
    a.tick_params(length=0, pad=3, labelsize=8)
    a.spines['bottom'].set_color('#97ABB0')
    a.spines['left'].set_visible(False)
    a.plot(x, loc, color=C, lw=1.8, marker='o', ms=5, markeredgecolor='white', markeredgewidth=0.4, zorder=3)
    a.plot(x, alt, color=D, ls=(0, (3, 2)), lw=1.55, marker='s', ms=4.65, markeredgewidth=0.95, markerfacecolor='none', zorder=4)
    a.set_title(chr(97 + idx) + '   ' + lin + ' in ' + co, loc='left', pad=5, fontsize=9.1, fontweight='bold', color=ink)
    a.annotate(f'{loc[-1]:.1f}%', (x[-1], loc[-1]), xytext=(0, -13), textcoords='offset points', ha='center', va='center', fontsize=8, color=ink, weight='bold')
    for v, col, dy in [(loc[0], C, 9), (alt[0], D, -9)]:
        a.annotate(f'{v:.1f}', (1, v), xytext=(13 if idx == 0 and dy < 0 else 0, 0 if idx == 0 and dy < 0 else dy), textcoords='offset points', fontsize=7.8, color=col, fontweight='bold', va='center', ha='center')
fig.text(0.016, 0.476, 'Lineage coverage (%)', va='center', ha='center', color=ink, fontsize=9, rotation=90)
fig.text(0.54, 0.03, 'Number of Placement IDs included', ha='center', va='center', color=ink, fontsize=9)
fig.legend([Line2D([0], [0], color=C, lw=1.8, marker='o', ms=5), Line2D([0], [0], color=D, lw=1.6, ls='--', marker='s', ms=4.8, markerfacecolor='white')], ['Ranked in the country shown', 'Ranked in the other country'], loc='upper center', bbox_to_anchor=(0.52, 1.01), frameon=False, ncol=2, fontsize=8.6, labelcolor=ink, handlelength=2.4, columnspacing=2.2)
fig.savefig(dest / 'Fig6.png', dpi=450)
fig.savefig(dest / 'Fig6.pdf')
plt.close()


# Figure 5. Coverage and precision for the reported groups.
ink = '#19313F'
gray = '#5D6F7A'
muted = '#B5C6CB'
pale = '#E3EBED'
blue = '#116A80'
ochre = '#B95421'
teal = '#087363'
mpl.rcParams['pdf.fonttype'] = 42
fig = plt.figure(figsize=(6.43, 3.52))
ax = fig.add_axes([0, 0, 1, 1])
ax.axis('off')
ax.set_xlim(0, 100)
ax.set_ylim(-1.1, 10.45)

def txt(x, y, s, sz=8, co=ink, weight='normal', ha='left', **kw):
    ax.text(x, y, s, color=co, fontsize=sz, fontweight=weight, ha=ha, va='center', **kw)

def ln(x, y, u, v, color='#CDD9DC', lw=0.6, **kw):
    ax.plot([x, u], [y, v], color=color, lw=lw, solid_capstyle='round', **kw)

def marker(x, y, c, m):
    ax.plot(x, y, marker=m, ms=5.5, color=c, mfc=c, mec='white', mew=0.5, lw=0, zorder=3)
marker(1.1, 9.85, ochre, 'o')
txt(3.1, 9.85, 'Dominant ID', 8.5, weight='bold')
marker(24, 9.85, blue, 'D')
txt(26, 9.85, 'Ranked group', 8.5, weight='bold')
txt(0, 8.7, 'Location', 7.9, gray, 'bold')
txt(20, 8.7, 'Lineage', 7.9, gray, 'bold')
txt(53.5, 8.7, 'Coverage (%)', 7.9, gray, 'bold', 'center')
txt(80, 8.7, 'One', 7.9, gray, 'bold', 'right')
txt(89.4, 8.7, 'Group', 7.9, gray, 'bold', 'right')
txt(100, 8.7, 'Precision\n(%)', 7.7, gray, 'bold', 'right')
ln(0, 8.18, 100, 8.18, ink, 0.85)
X = lambda x: 34 + 0.38 * x
for t in range(0, 101, 25):
    ln(X(t), 8.1, X(t), -0.26, pale, 0.65)
    txt(X(t), -0.73, str(t), 7.6, gray, ha='center')
for i, (where, name, one, cover, prec, ids) in enumerate(subjects):
    y = 7.57 - i * 0.98 - (0.34 if i >= 2 else 0) - (0.34 if i >= 4 else 0)
    if i in [2, 4]:
        ln(0, y + 0.65, 100, y + 0.65, '#BACBD0', 0.7)
    if i in [0, 2, 4]:
        txt(0, y, where, 8.4, ink, 'bold')
    txt(20, y, name, 8.4)
    ln(X(one), y, X(cover), y, '#B1C5CA', 2.05)
    marker(X(one), y, ochre, 'o')
    marker(X(cover), y, blue, 'D')
    txt(80, y, f'{one:.1f}', 8.3, ochre, 'normal', 'right')
    txt(89.4, y, f'{cover:.2f}', 8.3, blue, 'bold', 'right')
    txt(100, y, f'{prec:.2f}', 8.3, ink, 'normal', 'right')
ln(0, -0.32, 100, -0.32, ink, 0.75)
fig.savefig(dest / 'Fig5.png', dpi=450, facecolor='white')
fig.savefig(dest / 'Fig5.pdf')
plt.close(fig)


# Figure 1. Schematic tree, query assignments and grouped counts.
fig = plt.figure(figsize=(6.42, 2.42))
ax = fig.add_axes([0, 0, 1, 1])
ax.set_xlim(0, 100)
ax.set_ylim(0, 36)
ax.axis('off')
txt(0.2, 33.7, 'a', 11, ink, 'bold')
txt(4, 33.7, 'Placement on a shared tree', 9.5, ink, 'bold')
txt(52, 33.7, 'b', 11, ink, 'bold')
txt(56, 33.7, 'Counting individual and grouped IDs', 9.3, ink, 'bold')
ln(49.6, 1.4, 49.6, 30, pale, 0.9)
for x0, x1, y1, y2 in [(4, 10, 11, 26.5), (10, 22, 24, 29), (10, 18, 5, 17), (18, 29, 14, 20), (18, 26, 2, 8)]:
    ln(x0, (y1 + y2) / 2, x1, (y1 + y2) / 2, gray, 1.15)
    ln(x1, y1, x1, y2, gray, 1.15)
for x0, y in [(22, 29), (29, 20), (29, 14), (26, 8), (26, 2)]:
    ln(x0, y, 43, y, gray, 1.15)
    ax.plot(43, y, 'o', c=gray, ms=3.3)
ln(22, 24, 43, 24, gray, 1.15)
ax.plot(43, 24, 'o', c=gray, ms=3.3)

def tag(x, y, letter, c):
    ax.scatter([x], [y], s=104, marker='o', facecolor=c, edgecolor='white', lw=0.7, zorder=4)
    txt(x, y, letter, 7.5, 'white', 'bold', 'center', zorder=5)
for X0, Y0, s, c in [(34, 29, 'A', blue), (34, 24, 'B', teal), (34, 8, 'C', ochre)]:
    tag(X0, Y0, s, c)
txt(1, 29.5, 'Q1, Q2', 8, blue, 'bold')
txt(1, 23.7, 'Q3', 8, teal, 'bold')
txt(1, 8, 'Q4', 8, ochre, 'bold')
txt(54, 28, 'Query', 8, gray, 'bold')
txt(75, 28, 'Placement ID', 8, gray, 'bold', 'center')
txt(93, 28, 'Group', 8, gray, 'bold', 'center')
for i, (s, c) in enumerate([('A', blue), ('A', blue), ('B', teal), ('C', ochre)]):
    y = 23.45 - i * 5.9
    txt(55, y, 'Q' + str(i + 1), 8.5, c, 'bold')
    ln(61, y, 72.5, y, muted, 0.8)
    tag(75, y, s, c)
    ln(77.3, y, 83.5, y, muted, 0.8)
ln(83.5, 11.65, 83.5, 23.45, blue, 0.95)
ln(83.5, 17.55, 86.2, 17.55, blue, 0.95)
ln(83.5, 5.75, 86.2, 5.75, ochre, 0.95)
txt(93, 17.55, 'A + B  (3)', 8.4, blue, 'bold', 'center')
txt(93, 5.75, 'C  (1)', 8.4, ochre, 'bold', 'center')
fig.savefig(dest / 'Fig1.png', dpi=450, facecolor='white')
fig.savefig(dest / 'Fig1.pdf')
plt.close(fig)
```
